# *De novo* designed protein induces p53-mediated anticancer activity

**DOI:** 10.64898/2026.12.18.775093

**Authors:** Alexander Stevens, Qi Ying Neo, Thibault Vosselman, Bernhard Lohkamp, Pooja Sharma, Ali Miserez, Pavitra Kannan, David P. Lane, Michael Landreh

## Abstract

The tumor suppressor p53 is frequently inactivated in tumors through mechanisms such as mutation or through suppression of wild-type (WT) p53 by its negative regulator MDM2. Restoring WT p53 activity by inhibiting the MDM2-p53 interaction is therefore a promising therapeutic strategy. However, current approaches rely on small-molecule and peptide antagonists of MDM2, and none has resulted in an approved therapy. An alternative is to target the p53 transactivation domain (TAD) itself. Because the TAD is intrinsically disordered, it has remained undruggable by traditional structure-based approaches. Here, we use *de novo* protein design to generate binders of the MDM2-binding region of the p53 TAD. The designed binders induce diverse non-canonical conformations in the TAD, and the lead candidate binds with nanomolar affinity. The crystal structure of the complex confirms the design, in which the TAD adopts an extended conformation, unlike the helical conformation of its native binding partners. When delivered intracellularly, mediated by HP peptide coacervates, the binder induces p53-mediated cell death in cancer cells. Our findings show that *de novo* designed proteins can target the disordered p53 TAD and produce p53-dependent anticancer activity.

## Introduction

The tumor suppressor protein p53 responds to cell stress to protect the integrity of the genome, triggering cell cycle arrest, senescence, DNA repair, ferroptosis or apoptosis to prevent the proliferation of faulty cells and suppress cancer development^1^. Up to 50% of human cancers contain a p53 mutation that inactivates its function. In the cases which retain wild-type (WT) p53, its function is heavily compromised due to other mutations or dysfunctions in other genes. Given that compromised p53 activity enables tumors to proliferate^1,2^, multiple attempts have been made to drug p53, either by targeting mutations or by removing the source of WT p53 suppression^3^. A therapy which can achieve the latter can potentially treat 50% of cancers, as shown in mouse models where p53 expression can be turned on and off, establishing that tumors produced in a p53-deficient environment regressed once p53 expression was activated^4,5^.

The primary regulator of p53 activity is MDM2, which carries E3 ubiquitin ligase activity that targets the p53 transactivation domain 1 (TAD1, Fig. 1a). p53 in turn acts as a transcription factor for MDM2, leading to a negative feedback loop in healthy cells. Except for virally induced cancers, virtually all tumors which retain WT p53 show inhibition of p53 function by overactive MDM2^2^. Inhibiting the interaction of MDM2 and p53 has therefore emerged as a promising strategy to restore WT p53 activity.

**Figure 1.**
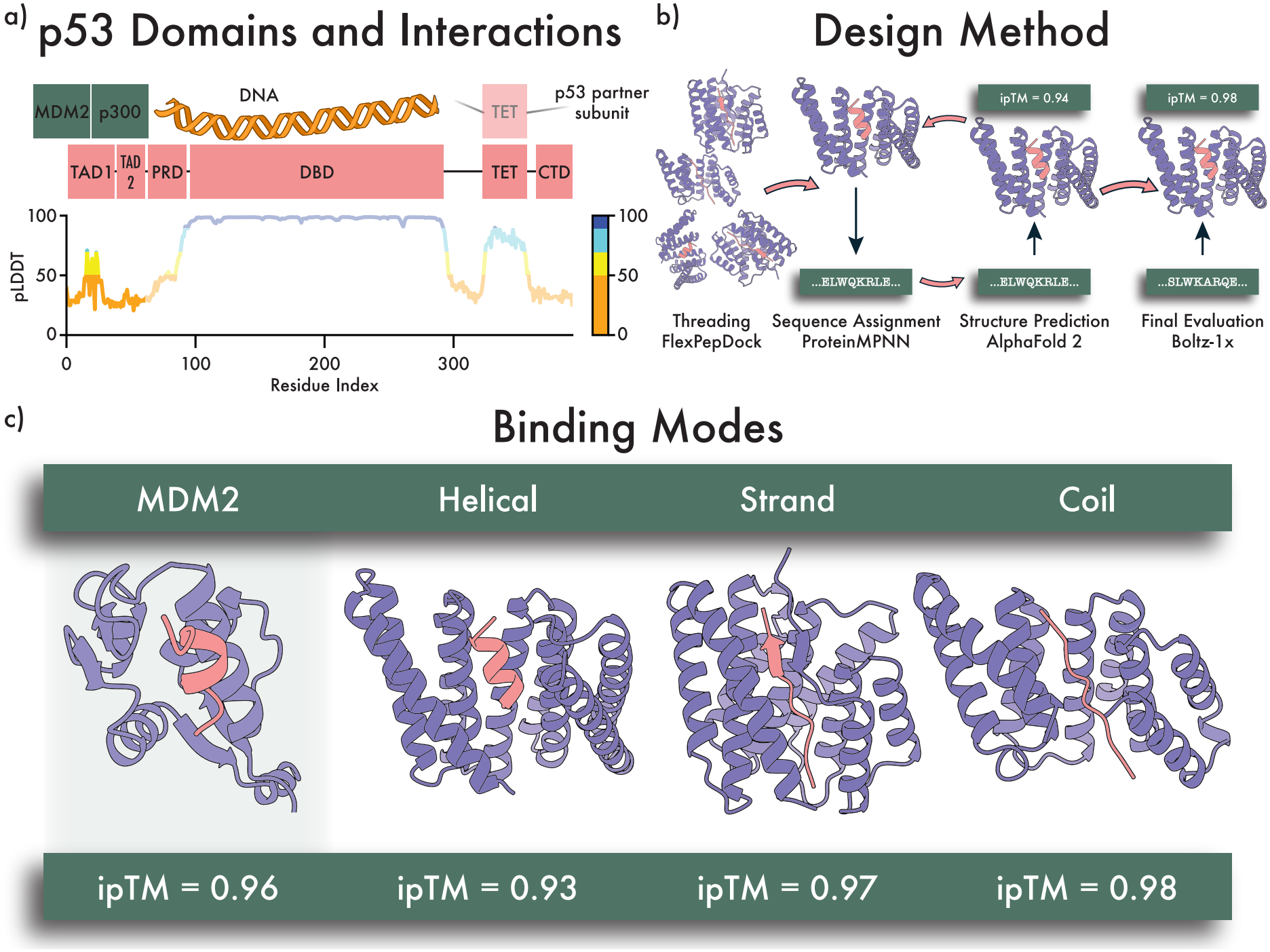
Designed de novo binders of the p53 TAD induce diverse non-canonical conformations upon binding. **a)** p53 map of domains and interaction partners, with residue-wise pLDDT as an approximation for disorder. The disordered TAD is highlighted, with a notable increase in pLDDT in the region of TAD1 that is helical when bound to MDM2 or p300. **b)** Protein design pipeline, augmenting Logos^11^ with an independent oracle in the form of Boltz-1x^18^. The target sequence was threaded through IDR-binding scaffolds, with the generated complexes being used to generate a sequence for the binder protein. This sequence is refolded and compared to the original. Refolded structures are then fed back to sequence assignment, and the process is looped until satisfactory results are achieved. Finally, generated sequences are refolded by an independent structure prediction model, generating unbiased metrics. Successful candidate binders are those with high scores from both models, and low RMSD between steps. **c)** The three TAD1 (salmon) binding modes generated by the de novo binders (lavender) compared to the naturally helical conformation when bound to MDM2. Displayed structures and listed ipTM’s were generated by Boltz-1x, with the highest scoring binder candidate of each class shown.

Current strategies to target the MDM2-p53 axis are based on small-molecule MDM2 antagonists, which bind to the p53 TAD1-binding region of MDM2 to prevent the interaction with and subsequent degradation of p53. The first of these compounds were Nutlins^6^, a series of cis-imidazoline analogs that can occupy the p53 binding site on MDM2 with high affinity. Similarly, stapled peptides can mimic the structure of the p53 TAD1 and outcompete binding to MDM2^7–9^. There have been many subsequent developments using the same strategy, both with new small molecules and with peptide drugs imitating TAD1. Neither Nutlin nor any of the other attempts has resulted in an approved therapy however, primarily due to toxicity in clinical trials following high dose requirements to achieve significant therapeutic effects, and possibly due to inhibition of other MDM2 functions, such as its role in gene expression and DNA repair^2,3,10^.

An alternative strategy would be to inhibit the MDM2-p53 interaction by targeting the p53 TAD itself. However, due to the intrinsically disordered nature of this domain, traditional structure-based approaches have proven ineffective, making the p53 TAD a prime example of an “undruggable” target. Protein design has emerged as a new tool that can bridge this gap. Proteins naturally interact between ordered and intrinsically disordered regions (IDRs). Hence by harnessing this ability we can drug IDRs^11^.

In addition to its challenging chemical nature, the p53 TAD is an important domain for many other purposes, as it is the site of interaction with transcription machinery vital to canonical p53 function (Fig. 1a). The transactivation-deficient p53 mutant p53^25,26^ which is mutated in the MDM2-binding region of TAD1, has been shown to lack the ability to induce apoptosis or cell cycle arrest. This suggests that drugging TAD1 might disable p53 function at the same time as it would increase p53 levels. Surprisingly, this deficient p53 still triggered senescence and retained strong tumor-suppressing abilities^12^. This finding was supported by a separate study of mutated p53, p53^3KR^, which was instead mutated to prevent acetylation of three key sites in the DNA-binding domain (DBD). Here, competence is lost for apoptosis, cell cycle arrest, and senescence, but tumor suppression remains^13^, suggesting that these three mechanisms are dispensable for tumor suppression, and that the MDM2-binding region of TAD1 can be disabled while retaining tumor suppression abilities. Pairing protein design with these studies suggests that it would be possible to target TAD1 with a designed protein binder to disable MDM2-mediated degradation of p53 without compromising its tumor suppression activity.

## Results

### Designing a *de novo* protein binder of the p53 TAD

To accomplish this goal, we used an augmented Logos pipeline^11^ (Fig. 1b). Suitable target sequences for this pipeline are 8–40 amino acids in length. From PDB structure 4HFZ^14^, we chose the TAD1 subsequence T_18_FSDLWK_24_, which comprises the transiently helical part of the MDM2-binding region. We extended the sequence slightly to increase the available interaction space. Only one residue was added to the C-terminus to avoid two consecutive identical amino acids, and two residues were added on the N-terminus to include the large polar glutamine for steric uniqueness. This left the final target sequence as Q_16_ETFSDLWKL_25_ (p53_16-25_).

This target sequence was fed into the threading step of Logos (Rosetta FlexPepDock^15^), generating complexes between the target and fold-inducing binder scaffolds. The complexes then went through sequence assignment via ProteinMPNN^16^ and refolding with AlphaFold 2^17^. Sequence assignment and refolding were looped until satisfactory AlphaFold metrics were obtained (see methods), and parallel refolding was done with Boltz-1x^18^ to obtain an unbiased judgement of the candidates. Amongst the top ten selected candidates, three distinct families of TAD1 binding modes were obtained (Fig. 1c). TAD1 preferentially adopts a helical conformation when bound to partners such as MDM2, and one binding mode does induce a helical conformation in p53. There are however two more binding modes, where p53 either forms a small β-sheet with a strand in the binder or takes a stabilized extended coil conformation. The latter also results in the highest *in silico* scores among all designs (Fig. 1c), even higher than the complex with the natural partner MDM2.

### A high-affinity binder does not rely on any previously known p53 binding characteristics

With a range of candidate binders to choose from, we sought to identify the strongest binder to move forward with. The ten candidates with the best *in silico* metrics were expressed, purified, and screened by Bio-Layer Interferometry (BLI) against a construct of the full p53 TAD. Nine out of ten candidates could be successfully expressed and displayed binding in BLI. Titration revealed the highest affinity candidate, hereafter called DOT (Defender Of TAD), to have a K_D_ of 13 nM (Fig. 2a). To confirm that the observed binding was to the target subsequence of TAD1, we turned to native Mass Spectrometry (nMS). Mass spectra of DOT with the 10-residue target peptide p53_16-25_ showed peaks corresponding in mass to a 1:1 complex, with no higher stoichiometries observed (Fig. 2b).

**Figure 2.**
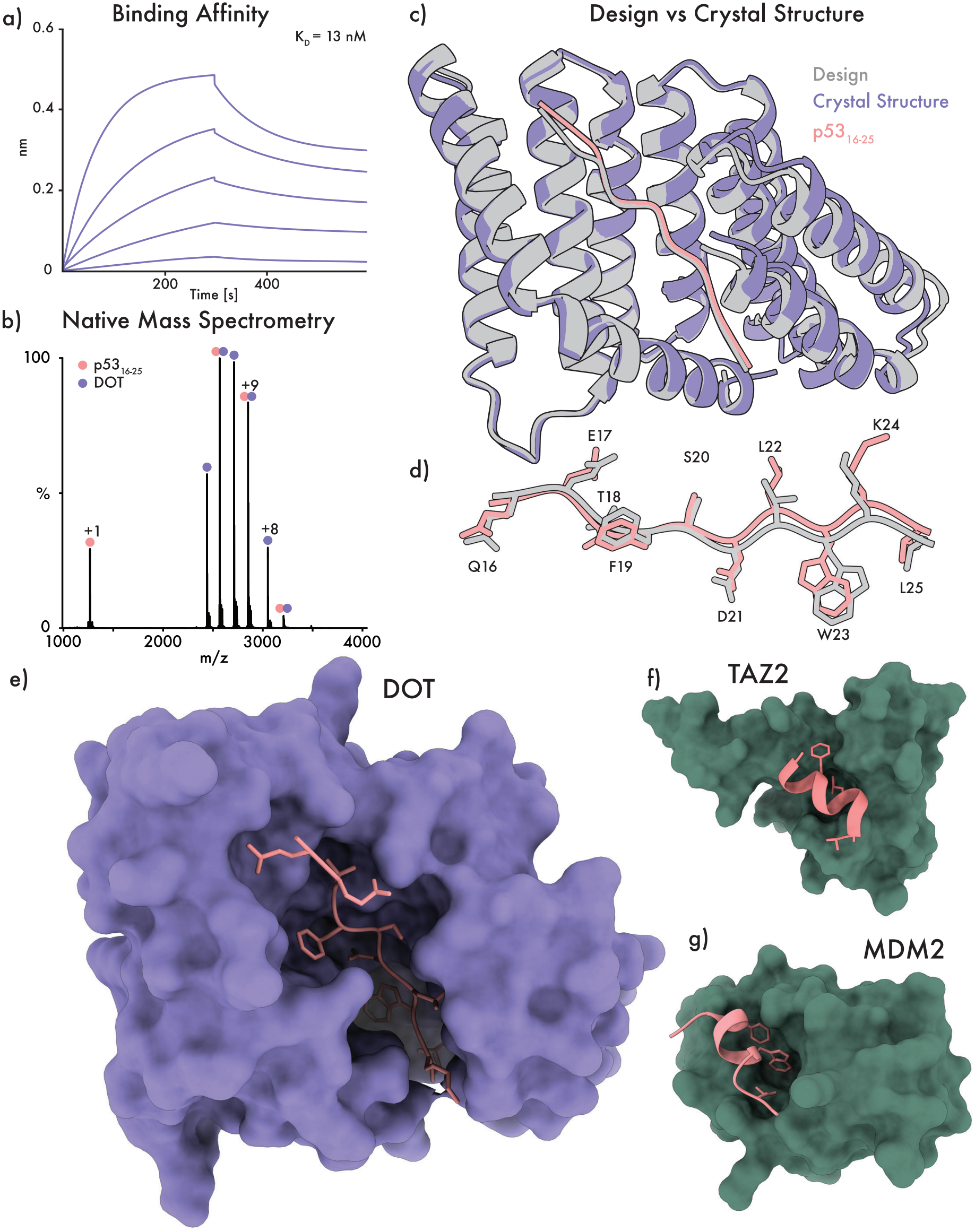
DOT, a high-affinity binder of the p53 TAD. **a)** BLI sensorgram of DOT binding TAD, indicating a K_D_=13 nM. **b)** Native mass spectrum of DOT (lavender) together with a twofold molar excess of p53_16-25_ (salmon). Charge states correspond to the mass of free peptide, free DOT, and peptide bound to DOT. **c)** X-ray crystal structure of DOT (lavender) bound to the p53_16-25_ peptide (salmon) superimposed on the predicted complex (grey). **d)** Target conformation with displayed side chains from the X-ray crystal structure (salmon) superimposed on the predicted target conformation (grey) of p53_16-25_. **e)** The conformation of p53_16-25_ (salmon) in the deep binding cleft of DOT (lavender), with side chains shown in deeper pockets within the cleft. **f)** p53_16-25_ (salmon) adopts a helical conformation when bound to the TAZ2 domain (green) of p300^19^ (PDB ID: 2K8F), with displayed side chains for key residues F_19_, L_22_, L_25_. **g)** p53_17-27_ (salmon) in helical conformation bound to MDM2^14^ (green, PDB ID: 4HFZ), with displayed side chains for key residues F_19_, W_23_, L_26._

Next, we investigated whether DOT matched its design and extended coil binding mode using X-ray crystallography. We obtained a structure of DOT bound to the p53_16-25_ target peptide (Fig. 2c, d, e) refined to a resolution of 1.19 Å. Comparison with the design yielded a backbone atom RMSD of 0.72 Å, confirming the predicted structure. Importantly, the p53_16-25_ adopts a non-canonical extended conformation (Fig. 2d), unlike the induced α-helix observed in complexes with its native partners the TAZ2 domain (Fig. 2f) of p300^19^ or MDM2^14^ (Fig. 2g). Both native binders use hydrophobic clefts to recognize three-residue epitopes formed by the helical TAD1, with key side chains (F_19_, W_23_, L_26_ and F_19_, L_22_, L_25_ for MDM2 and TAZ2 respectively^14,19^) extending into pockets in the host (Fig. 2f, g). In the case of DOT, the entire p53_16-25_ peptide is located within a deep cleft, with every sidechain extending into a deeper pocket and/or participating in a hydrogen bond with DOT (Fig. 2e).

### Anticancer activity of *DOT* in cancer model cells

Having established that DOT binds p53_16-25_ with high affinity we investigated whether it could induce p53-mediated cell death, despite blocking TAD1. To deliver DOT across the cell membrane, we utilized peptide coacervate microdroplets from the HB*pep*-SP peptide family^20,21^, more specifically the version called “HP”^22^. The latter is a histidine-rich peptide which phase-separates into coacervate microdroplets in a pH-dependent manner, a self-assembly process during which macromolecular cargos (here DOT) are concomitantly recruited within the coacervates with high efficiency. Cargo-loaded HP coacervates are readily taken up by cells via macropinocytosis^23^. Critically, the peptide contains a self-immolative moiety that enables intracellular disassembly of the coacervates activated by upregulated glutathione (GSH) in tumor cells, ultimately releasing their cargo in the cytosol (Fig. 3a).

**Figure 3.**
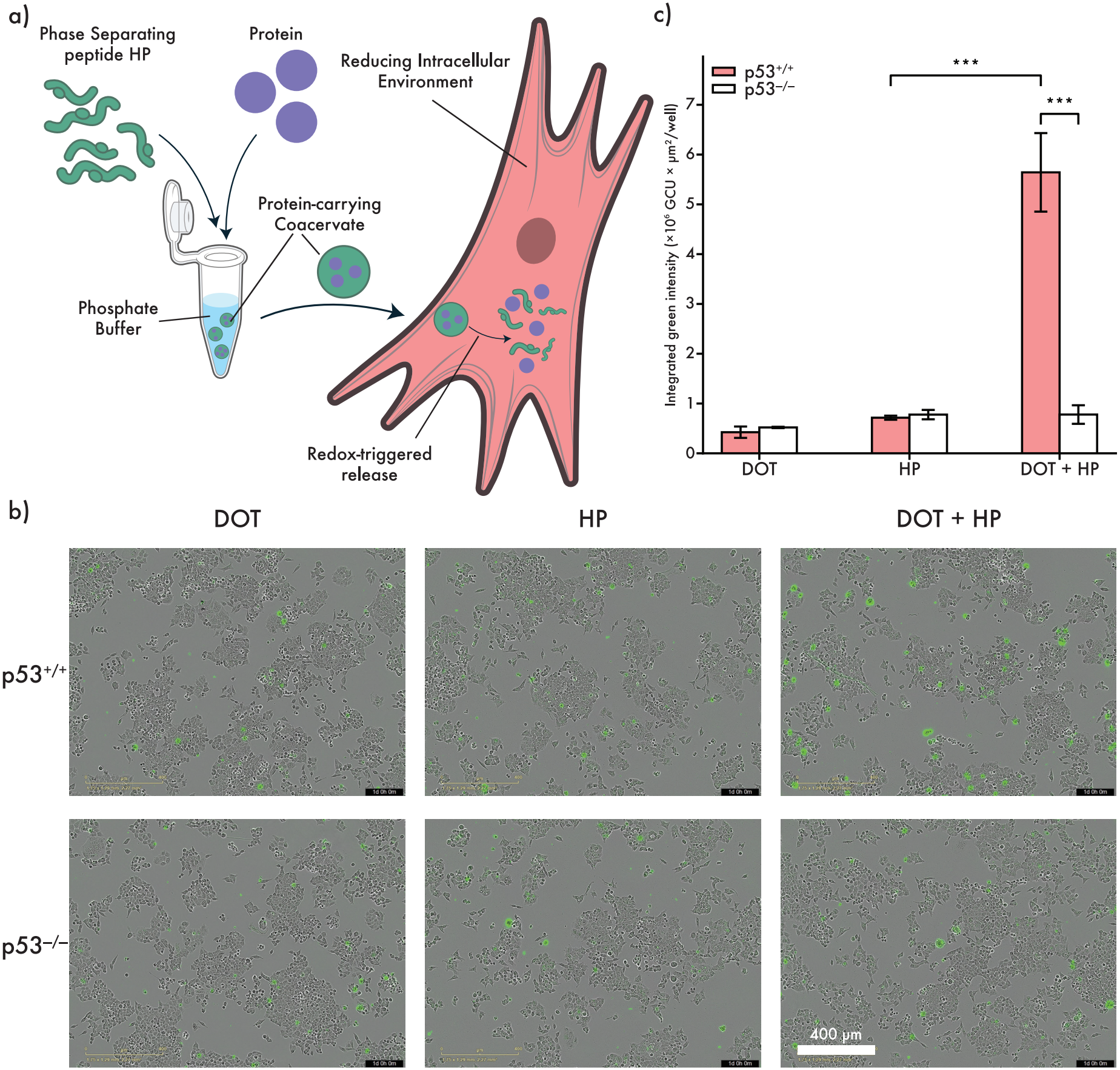
p53-mediated anticancer activity of DOT. **a)** Intracellular recombinant protein delivery using HP coacervates. **b)** Adding DOT-carrying coacervates to the medium of HCT116 cells induces p53-mediated cell death, indicated here 24 h post-treatment by microscopy showing green fluorescence from 10 nM SYTOX Green. **c)** Quantification of cell death 24 h after treatment using integrated green intensity of SYTOX Green fluorescence, showing a significant increase in treated p53^+/+^-cells compared with controls and p53^-/-^-cells. Significance was calculated with a two-way ANOVA on log_10_-transformed integrated intensity, followed by Šídák’s multiple comparisons test; n = 3 wells per condition; bars show mean ± SEM.

We treated colorectal HCT116 p53^+/+^ or p53^-/-^ cancer cells with DOT, HP, or HP coacervates loaded with DOT, and monitored cell survival in real-time using the cell-impermeable SYTOX Green dye, which stains DNA in dead and dying cells. After 24 h, a significant increase in green fluorescence was observed in p53^+/+^ cells treated with HP coacervates carrying DOT, but not in p53^-/-^ cells. Furthermore, no increases were measured when either p53^+/+^ or p53^-/-^ cells were treated with only DOT or HP (Fig. 3b, c). This observation indicates that intracellular delivery of DOT specifically induces cell death in a p53-dependent manner, in line with the hypothesis that DOT blocks access of MDM2 to TAD1.

## Discussion

Its central role in tumorigenesis makes p53 an attractive target for cancer therapy, but due to its challenging chemical nature, current strategies have focused instead on targeting its folded binding partner MDM2. In this study, we establish an alternative approach, leveraging the advances in protein design to target the p53 TAD directly. We report a *de novo* designed protein that binds the MDM2-binding region of TAD1 with high affinity and induces p53-mediated cell death.

While we measured increased p53-mediated cell death in treated vs untreated cells, the results fall short of massive cell death. While we do not know the exact mechanism by which DOT induces cell death, we hypothesize that, like p53^25,26^ or p53^3KR^, p53 in complex with DOT is transactivation-deficient and unable to induce normal apoptosis and cell cycle arrest, but that it is capable of inducing ferroptosis by transcriptional repression of SLC7A11^12,13,24^. SLC7A11 is one part of system X_C_^-^, the cystine/glutamate antiporter responsible for supplying cystine which converts to cysteine, the rate-limiting precursor to the GSH used by GPX4 to reduce lipid peroxides and avoid oxidative-stress induced ferroptosis. DOT-bound p53 should therefore be able to induce massive cell death via ferroptosis, yet we make no such observations. A possible explanation is that the HCT116 cell line may lack ALOX12, a lipoxygenase that can trigger ferroptosis independently of GPX4^25^. p53 activates ALOX12 indirectly: by repressing *SLC7A11* transcription, it releases ALOX12 from inhibition by SLC7A11. An ALOX12 deficiency could therefore infer a reduced ability to trigger p53-mediated ferroptosis.

Beyond p53, this study demonstrates the potential of our methodology, combining protein design with HP coacervates-mediated delivery for targeting an intracellular disordered target. Most of these numerous targets remain undrugged due to the inability of small molecules to target IDRs and the inability of antibodies to enter the cell. Our approach could be applied broadly as we bridge both of those gaps. Protein design provides an inexpensive way to produce high-quality drug leads to IDRs, and HP coacervates allow us to rapidly deliver recombinant proteins intracellularly, cutting down lead times to first-in-cell experiments compared to establishing engineered cell lines or using viral vectors for delivery.

In summary, our strategy opens new avenues for p53 research, both for potential future therapies, but also for expanding our understanding of p53 function. Previous efforts to probe the function of TAD1 have relied on mutations which can carry unintended or unnoticed effects. It could be speculated that DOT can selectively block TAD1 without affecting other p53 functions, making it a potential precision tool for dissecting overlapping p53 activities.

## Acknowledgements

Protein 3D structure determination was performed by the Protein Science Facility, Karolinska Institutet (http://ki.se/psf). We thank Dr Martin Moche for the assistance, and the MAX IV light source for allocation of BioMAX beamtime to project 20240332. Computations were performed at NSC Tetralith provided by the National Academic Infrastructure for Supercomputing in Sweden (NAISS) and PReSTO funded by the Swedish Research Council through grant agreement no. 2022-06725 (NAISS) and 2018-06479 (PReSTO). TEV protease was also provided by the Protein Science Facility at Karolinska Institutet, Stockholm, and we would like to thank Dr Emilia Strandback, Dr Henry Ampah-Korsah and Dr Tomas Nyman for the assistance.

## Author Contributions

A.S. conceptualized the study, performed the computational protein design, designed constructs, expressed and purified all proteins, designed and performed nMS and BLI assays, designed and performed cell biology experiments, and analyzed all data. B.L. assisted with crystallography. Q.Y.N. cultured cancer model cell lines and contributed to cell biology experiments. T.V. contributed to cell biology experiments. P.K. supervised the cell biology.

A.M. and P.S. provided the HP peptide. D.P.L. and P.K. provided guidance on cell biology and p53 biology. M.L. supervised the research. A.S. drafted the manuscript with input from all authors. All authors reviewed and commented on the manuscript.

