## Supplementary Information for "*De novo* designed protein induces p53-mediated anticancer activity"

1: Department of Cell and Molecular Biology, Uppsala Universitet, Uppsala, Sweden
2: Department of Microbiology, Tumor and Cell Biology, Karolinska Institutet, Solna, Sweden
3: Center for Sustainable Materials (SusMat), School of Materials Science and Engineering, Nanyang Technological University, Singapore
4: Department of Medical Biochemistry and Biophysics, Karolinska Institutet, Solna, Sweden
5: School of Biological Sciences, Nanyang Technological University, Singapore
*: Correspondence: pavitra.kannan@ki.se, david.lane@ki.se, michael.landreh@icm.uu.se


#### Table of contents:


Materials and methods
Supplementary references

### Materials and methods

#### Protein design

<u>Binder generation</u>

The target sequence was fed into the first step of the logos pipeline[1] (threading with Rosetta FlexPepDock[2]), generating initial binder complexes. Sequence assignment in the second step was carried out as described, as was refolding and filtering. Additionally, refolding was carried out in parallel with Boltz-1x to cross-reference scores from the built in AlphaFold 2[3]. Candidates were filtered as described and fed back into the sequence assignment step, starting the loop anew. This loop was repeated until satisfactory scores were obtained from AlphaFold 2 and Boltz-1x[4], which ended up being three times. At this point, the scores for the final 188 designs were exported to a spreadsheet. This sheet was sorted for each metric to note leading candidates for each. The ten best ipTM scoring candidates from Boltz-1x which did not have disqualifying poor scores on any other metric from both Boltz-1x and AlphaFold 2 (meaning that both models had to be in agreement on the quality of the candidate) and which passed a visual inspection of the Boltz-1x predicted structures were selected. The metrics being considered from AlphaFold 2 and Logos were ipTM, ranking_confidence, and interface_rmsd. From Boltz-1x it was ipTM and confidence_score. For AlphaFold 2 ipTM, anything exceeding 0.9 was considered sufficient if other metrics were good, and anything exceeding 0.95 was considered good. Ranking_confidence over 93 was considered sufficient if other metrics were good, and anything exceeding 94.5 was considered good. For interface_rmsd, anything exceeding 1 was discarded. Boltz-1x ipTM and confidence_score were both considered good if exceeding 0.95.

#### Protein production

Chemicals were purchased from Sigma unless noted otherwise.

<u>Plasmids:</u>

Candidate amino acid sequences were placed into a construct with the components 6xHis – TEV cleavage site – Binder, and were translated to DNA sequences via GenScript Codon Optimization for *E. coli*, which was then synthetically produced and cloned into pET-11b plasmids with GenScript FLASH Gene.

<u>Expression:</u>

Plasmids were transformed into BL21(DE3) chemically competent *E. coli* cells (New England Biolabs). Transformations were plated onto LB agarose plates with 100 µg/mL ampicillin and incubated overnight at 37°C. Single colonies were inoculated into 20 mL LB medium with 100 µg/mL ampicillin and incubated overnight at 37°C, 150 rpm rotation. 500 ml cultures were inoculated with 10 mL of these starter cultures and incubated at 37 °C, 150 rpm rotation until $OD_{600}$ = 0.8-1.0. Expression was induced with 500 µM IPTG and left to incubate for 18 h at

18°C, 150 rpm rotation. Cultures were harvested via centrifugation (20 min, 5000 x g, 8°C) and resuspended in TBS.

##### Purification:

Cells were lysed via sonication (6 min, 40% amplitude, 2s on, 8s off) and lysates spun down (20 min, 20000 x g, 8 °C) and filtered through 0.22 mm nanopore syringe filters. Filtered lysates were purified via Ni affinity chromatography using a His-Trap column on an Äkta Go HPLC (Cytiva), with elution by TBS containing 500 mM Imidazole, added as a gradient from 10-100% over 5 column volumes. Fractions with a high $A_{280}$ signal were collected, pooled, and dialyzed overnight against 1 L TBS overnight. The dialyzed solutions were digested with TEV protease (provided by Protein Science Facility, Karolinska Institutet) overnight with 1 mM TCEP. Finally, a reverse Ni affinity chromatography (HisTrap HP, Cytiva) step was carried out to remove uncleaved binder, TEV protease, and other contaminants, leaving a solution of highly pure binder candidate in TBS.

#### Affinity screening and measurement

##### BLI:

Streptavidin biosensors (Sartorius Octet SAX2) were used on a Fortebio Octet Red. The target protein consisted of biotinylated sfGFP fused to the N-terminal TAD disordered region of p53. The buffer used in all solutions was PBST (PBS + 0.5%(v/v) Tween-20), and all experiments were carried out in 96-well plates. The regeneration solution consisted of 10 mM Glycine pH 1.7 (Sartorius). The BLI was performed as specified in table S1, with each loop measuring data for one out of five concentration steps in a titration series of values diluting by thirds starting at 10 mM and ending at 123 nM. For the leading candidate the experiment was repeated with a lower concentration titration series of four values diluting by thirds starting at 500 nM and ending at 6.2 nM. Kinetics were analyzed and $K_D$ was determined with Fortebio Octet software.

**Table S1: BLI assay steps**

| | Assay Step | Time [s] | Solution |
| --- | --- | --- | --- |
| | Baseline | 30 | PBST |
| | Loading | 1200 | sfGFP-TAD |
| **loop 5x:** | Baseline | 120 | PBST |
| | Association | 300 | Binder |
| | Dissociation | 300 | PBST |
| | Regeneration | 5 | Regen. Sol. |

### Native mass spectrometry

*Materials and Methods*

<u>Solution preparation:</u>

DOT was expressed and purified as described previously. The $p53_{16-25}$ peptide was purchased from GenScript TurboTide and reconstituted in water. DOT and peptide were both buffer exchanged to 200 mM Ammonium Acetate, pH 8, using Zeba spin desalting columns (Thermo Fisher Scientific). In order to be able to detect free peptide and DOT-peptide complex simultaneously, a molar excess of peptide was used, with the final sample solution consisting of 5 µM DOT and 10 µM peptide.

<u>Native Mass Spectrometry:</u>

Mass spectra were acquired on a Q Exactive Plus (Thermo Fisher Scientific), modified for high-mass analysis (MS Vision, NL). The capillary voltage was set to 1.5 kV, the source temperature to 30 ºC and the fore vacuum (ion source) was set to 2 mbar. Data was analyzed using Xcalibur 2.2 (Thermo Fisher Scientific).

### X-ray crystallography

<u>Protein crystallization, crystal cryoprotection and harvesting</u>

After protein expression and purification, the DOT protein was concentrated in Amicon Ultra centrifugal filtering units into 15 mg/ml (0.6 mM) in a storage buffer consisting of 150 mM NaCl and 25 mM Tris, pH 8.

The binary DOT and $p53_{16-25}$ peptide complex was prepared by co-crystallization using the sitting-drop method in 96-well UVXPO-3LENS plates using a mosquito crystallization robot. Initially, a 50 mM peptide stock solution was made by dissolving the $p53_{16-25}$ peptide in 1 M Tris pH 8 buffer. Then the $p53_{16-25}$ peptide stock was mixed with DOT, 1:50, resulting in an almost two-fold excess of $p53_{16-25}$ peptide (1 mM) to DOT protein (0.6 mM). Then with the mosquito robot, 200 nl of DOT and $p53_{16-25}$ peptide were mixed with 100 nl well solution consisting of 20%w/v PEG 6k, 0.01 M Zinc Chloride, and 0.1 M HEPES buffer pH 7, and incubated in 4 °C. Crystals appeared after 1 day, grew for two days, and then harvested on day 16.

All crystals were harvested and cryoprotected by adding 500 nL cryo solution, consisting of 75 % well solution and 25 % of 87 % v/v glycerol, to the 300 nL drop, before pickup by dual-thickness micro loops and flash frozen in liquid nitrogen.

<u>X-ray data collection and 3D structure refinement</u>

The binary DOT and $p53_{16-25}$ peptide complex crystallized in space group $P\ 2_1\ 2_1\ 2$, with one molecule in the asymmetric unit, and was refined to 1.19 Å.

X-ray diffraction datasets were collected at 100K at MAX IV beamline BioMAX[5] in Lund Sweden using wavelength 0.72932 Å. During X-ray data collection the crystal was rotated 0.1 degrees per image and 3600 images with 2 ms exposure time at 100 % transmission were collected to achieve 360 degrees of diffraction data processed by XDS[6,7] via autoPROC[8,9]. All tested crystals diffracted X-rays very anisotropically, therefore all datasets were treated with elliptical resolution cut-off using Staraniso[10] prior to molecular replacement. Elliptical resolution cutoff gives a lower spherical completeness compared to regular spherical resolution cutoffs (Table 1), however electron density maps and average intensity divided by standard deviation for each reflection is improved. For X-ray data scaling, molecular replacement and refinement, software from the CCP4 suite[11] was used such as Aimless[12], Phaser[13], Refmac5[14], Coot[15] and BUSTER[16].

#### Cell culture

On day one, 5000 cells were seeded per 100 mL/well in a Corning 96 well black plate. Empty wells were filled with 100 mL sterile water to reduce evaporation, before incubation overnight. On the second day, for both $p53^{+/+}$ and $p53^{-/-}$ cells, treatment was performed with coacervates, 20 µM DOT, and coacervates formed in the presence of 20 µM DOT, in separate wells. Treated cells were incubated for five hours, before adding the detection reagent SYTOX green at a concentration of 10 nM. Wells were then imaged by an Incucyte plate reader every 3 hours. To quantify cell death, using measures such as confluence was not applicable as the algorithms for this would detect coacervate particles as cells, leading to inconsistencies between conditions. Instead, integrated green intensity was calculated for three separate images of different locations in each well using the Incucyte software 24 h after treatment, and extrapolated to per-well values. Significance was calculated with a two-way ANOVA on $\log_{10}$-transformed integrated intensity, followed by Šídák's multiple comparisons test; n = 3 wells per condition.
